# ont-region-report: an auditable gene centered regional evidence report for Oxford Nanopore sequencing

**DOI:** 10.64898/2026.12.09.772603

**Authors:** Elisson Lopes, Xiaowu Gai

## Abstract

Oxford Nanopore Technologies (ONT) data combine long range sequence context with direct modified base observations, enabling locus specific epigenetic analysis. A regional modification profile gains scientific meaning when its estimates are interpreted together with coverage, haplotype context and the site level evidence supporting them.

We developed ont-region-report to integrate read coverage and haplotype context with site modified base evidence, allowing users to examine both the distribution of DNA modification across a genomic region of interest and the observational support underlying that pattern. Each regional estimate is reported with the retained sites and modified and valid calls used in its calculation, allowing differences within and among profiles to be evaluated in relation to their support.

We applied ont-region-report to investigate SNRPN region using the public ONT Genome in a Bottle 2023.05 HG002/NA24385 alignment (BioSample SAMN03283347). Requiring at least 10 valid modification calls per site retained nearly all sites in the combined profile and left its minus strand 5mC estimate near 64.4%. In contrast, only approximately one third of sites remained in the profile supplied as the non-HP1/HP2 residual group, increasing its estimate from 62.8% to 64.7%. By relating each regional estimate to the sites contributing to it, the analysis distinguished a stable aggregate profile from a subset whose apparent methylation level depended more strongly on observational support.

Across five fibroblast samples from patients with mitochondrial disease, ont-region-report characterized POLG profiles with HP1 and HP2 5mC estimates ranging from 58.5% to 72.8%, while ungrouped estimates ranged from 60.2% to 87.7% and had uneven valid call support. Regional 5hmC remained low relative to 5mC. By reporting these estimates with their supporting observations, the analysis related regional percentage differences to the evidence available for their calculation. Together, the SNRPN and POLG applications demonstrate that ont-region-report supports characterization of DNA modification patterns within and across samples while retaining the coverage and haplotype context needed to evaluate their stability and comparability.

## 1. Introduction

Nanopore sequencing produces long basecalled reads and supports model-based inference of cytosine modification from the electrical signal associated with each read [1,2]. Alignment maps the reads and their associated modification calls to reference coordinates and strands, and phased variants can be used to associate eligible aligned reads with a haplotype [3–5].

At a genomic interval, the estimated level of cytosine modification depends on which sites satisfy the minimum requirement for valid calls and on the modified and valid calls recorded at each retained site [6]. Aggregating these counts across sites yields a regional estimate weighted by call counts, whereas alignment coverage describes the abundance and distribution of mapped reads across the interval. These evidence scales provide complementary information: the regional percentage describes modification among valid calls, while alignment and haplotype context describe observations from long reads spanning the locus.

Regional modification data can be examined through visualization, interactive exploration and statistical summarization. Methylartist visualizes modified-base patterns across genomic loci [7], methylmap supports regional exploration across samples and cohorts [8], and RBedMethyl supports filtering and statistical summaries of bedMethyl data within selected intervals [9] (Supplementary Table S7).

We developed ont-region-report to synthesize modification evidence into a regional epigenomic profile within a defined genomic interval. The resulting profile places modification estimates within their genomic, strand and haplotype context and retains the quantitative evidence required for their interpretation.

## 2. Design and Implementation

### 2.1 Regional analysis workflow

ont-region-report constructs a regional profile by identifying aligned reads and modification records that overlap a genomic region of interest. The reference sequence defines the genomic context, while optional gene annotation locates the observations relative to annotated features. Alignment data describe read coverage and haplotype assignments, and modification records provide the counts used to estimate DNA modification across the interval. The analysis uses previously generated alignments, haplotype assignments and modification calls.

To characterize how DNA modification varies along the region, the algorithm calculates modification percentages within successive genomic windows and across the complete interval. Separate profiles are constructed for each supplied dataset, allowing patterns in the combined data to be examined alongside those in the designated haplotype and residual groups. For each window and the complete interval, the accompanying counts specify the number of calls classified as modified and the total number of valid calls used to calculate the modification percentage.

The HTML report presents these profiles together with the available alignment and annotation summaries, while accompanying tables retain the detailed numerical results. Multiple configurations can be processed in batch, with each analysis producing an independent report. Input requirements, coordinate conventions and example commands are provided in the Supplementary Methods.

### 2.2 Regional report construction

Alignment records overlapping the selected interval are filtered by mapping quality and SAM flags. By default, unmapped, secondary, supplementary, QC-failed and duplicate records are excluded. Alignment coverage is summarized from the retained records. The proportion carrying haplotype tags is calculated as the number of retained records with HP=1 or HP=2 divided by the total number of retained alignment records. This proportion describes the occurrence of haplotype assignments in the alignment data.

Modification summaries are calculated separately for each supplied bedMethyl dataset, modification code and recorded strand category. Sites contribute to an estimate when the number of valid calls recorded in the supplied data meets the configured minimum threshold. Qualifying sites throughout the requested interval are included, including those outside annotated exons; gene annotation and reference-derived CpG sites provide genomic context. The modification percentage is calculated as 100 multiplied by the sum of modified calls divided by the sum of valid calls across retained sites. This calculation is applied to the complete interval and to genomic windows anchored to its start. A window with valid calls but no modified calls has an observed modification percentage of zero; a window without retained observations has no estimate.

The algorithm assesses whether counts in the supplied combined data agree with the corresponding sums from the haplotype and residual groups. This comparison is performed when the combined data contain records and all three component roles are declared: haplotype 1 (HP1), haplotype 2 (HP2) and residual. The residual role denotes observations intended to fall outside HP1 and HP2 under matched upstream filters. Records are matched by contig, start, end, strand and modification code across all sites represented in any group. Where all four records are present, each of the eight count fields in the combined record is compared with the sum of the corresponding component counts (field definitions in Supplementary Algorithm S2). Missing records are identified separately and are not treated as zero counts. Agreement establishes consistency among the supplied counts, not a complete and nonoverlapping partition of individual reads.

## 3. Evaluation Design

Regional methylation profiles reflect both the modification levels at individual sites and the valid calls contributing to the regional estimate. We evaluated ont-region-report to determine whether it represents these measurements consistently while retaining the quantitative information needed to interpret methylation patterns within a genomic region of interest.

We used ONT data from the human reference sample HG002 (NA24385; NCBI BioSample SAMN03283347) to characterize regional DNA modification across the *SNRPN* interval, GRCh38 chr15:24,820,000–24,990,000 (one-based inclusive). The haplotagged alignment was obtained from Oxford Nanopore’s Genome in a Bottle (GIAB) 2023.05 release [10,11], and four separately supplied bedMethyl files represented the combined, HP1, HP2 and user-declared non-HP1/HP2 residual groups. The chromosome 15 reference sequence was matched to the alignment header, and GENCODE release 50 basic annotation for GRCh38.p14 supplied gene and feature context [12].

For each group and strand, 5-methylcytosine (5mC) and 5-hydroxymethylcytosine (5hmC) were summarized across the complete interval and within successive one-kilobase windows. The combined and component datasets were also compared at individual sites to assess record presence and, where all four records were present, agreement between the combined counts and the corresponding component sums.

The sensitivity of these regional estimates to site inclusion was examined by varying the minimum requirement for valid calls. Modification estimates, contributing site counts and valid-call totals were recalculated at thresholds of 1, 5 and 10 valid calls per site, separately for each group, modification and strand. Alignment summaries were evaluated under minimum mapping quality (MAPQ) thresholds of 0, 20 and 30. At the baseline requirement of one valid call per site, window completeness was assessed against the expected grid of 171 windows for each group, modification and strand; the final window ended at the interval boundary. Two controlled changes at a prespecified site examined the distinction between missing observations and discordant counts: an HP1 record was removed in one test, and its counts were altered while retaining the record in the other. The combined record was unchanged in both tests.

Regional modification profiles were compared descriptively across five existing *POLG* reports, one per fibroblast sample from patients with mitochondrial disease. The reports covered GRCh38 chr15:89,300,198–89,339,861 (one-based inclusive) and contained alignment data and separate HP1, HP2 and EPI2ME-ungrouped modification summaries. Analyses used 500-bp windows, at least one valid call per site, MAPQ 0 and the alignment exclusions described in §2.2. For each sample and group, regional 5mC and 5hmC estimates were examined alongside the modified and valid-call counts from which they were calculated. The proportion of retained alignment records carrying HP=1 or HP=2 provided a separate summary of haplotype assignment.

We compared reported regional modification estimates and their contributing counts with independent calculations from the same inputs to assess the numerical consistency of regional aggregation.

Report construction was evaluated using ONT data generated from native and whole-genome-amplified DNA from *Helicobacter pylori* strain 26695, obtained from release V0.2 of the ONT Methylation Benchmarking Datasets [13,14]. CpG 5mC pileups were generated with Modkit version 0.6.4, a probability threshold of 0.8, and the matched reference. For each input, we recorded the validation outcome and the numbers of overlapping alignment records and validated bedMethyl rows (Supplementary Methods).

The native *H. pylori* dataset was used to evaluate reproducibility across input formats and computational resource requirements over intervals of 1 kb, 10 kb, 100 kb and 1 Mb. Two paired workloads were evaluated: BAM or CRAM alignments with the reference sequence, and plain or bgzip bedMethyl summaries with the reference sequence. Alignment workloads contained no bedMethyl inputs; bedMethyl workloads contained no alignment inputs. Each configuration was processed three times at each interval size, giving 48 runs. BAM and CRAM records and index statistics were checked for equivalence; plain and bgzip bedMethyl inputs were compared after decompression. Scientific tables were compared across equivalent formats and repeated builds. Runtime, peak resident memory, and output bundle size were recorded, with means and standard deviations calculated across repetitions. Builds ran sequentially in a fixed order on one computer under a fixed software environment, without a warm-up or cache-control phase.

## 4. Results

### 4.1 Regional modification profiles at SNRPN

Regional profiling of the SNRPN interval in HG002/NA24385 (Figure 1A) showed similar combined 5mC estimates on the plus and minus strands, at 64.74% and 64.37%, respectively (Supplementary Table S4). Estimates for HP1 and HP2 ranged from 64.16% to 65.59% across the two strands, compared with 61.93% to 62.76% in the residual group. Regional 5hmC estimates were lower across all four groups, ranging from 1.18% to 1.48%.

**Figure 1.**
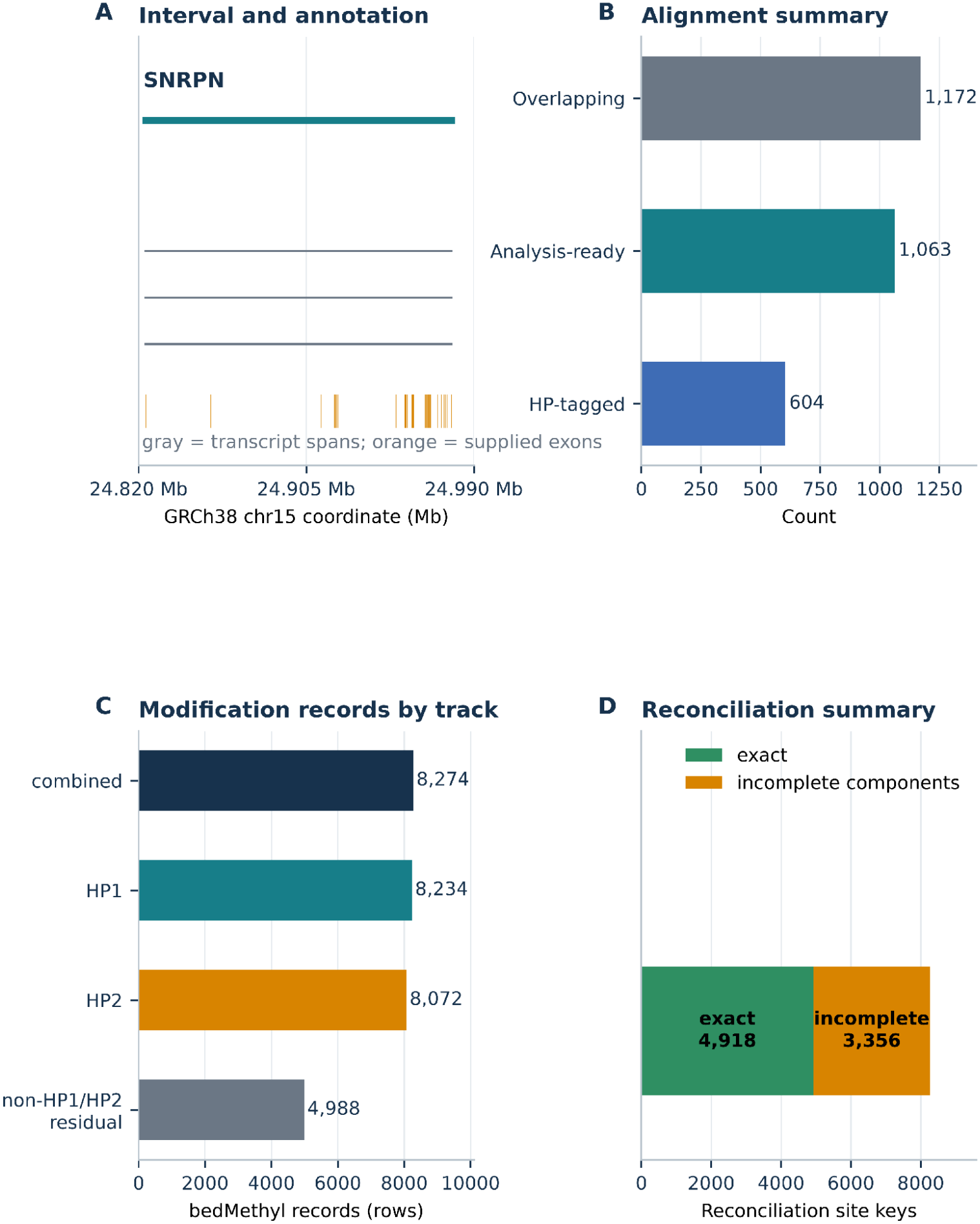
Regional evidence and reconciliation of declared tracks at the HG002 SNRPN interval. (A) GRCh38 chr15:24,820,000–24,990,000 with the supplied SNRPN annotation, selected transcript spans and exon positions. (B) Counts of overlapping, analysis-ready, and HP-tagged alignment records. The HP-tagged category includes analysis-ready alignment records carrying HP=1 or HP=2. (C) bedMethyl row counts for the combined, HP1, HP2, and user-declared non-HP1/HP2 residual tracks. (D) Reconciliation of the combined track with its three declared component tracks. Among 8,274 combined-track site keys, each defined by contig, start, end, strand and modification code, 4,918 had all three component rows and exact equality across the eight prespecified count fields, whereas 3,356 had incomplete component evidence. This reconciliation summarizes record presence and count consistency among the declared tracks. Displayed genomic positions are numbered from one and include both interval boundaries; calculations use intervals numbered from zero and exclude the upper boundary.

At one-kilobase resolution, the plus-strand 5mC estimates differed locally between HP1 and HP2. For example, in the window at GRCh38 chr15:24,975,000–24,975,999, the 5mC estimate was 100% for HP2 and 32.5% for HP1, based on 69 modified calls among 69 valid calls and 13 among 40, respectively (Figure 2D).

**Figure 2.**
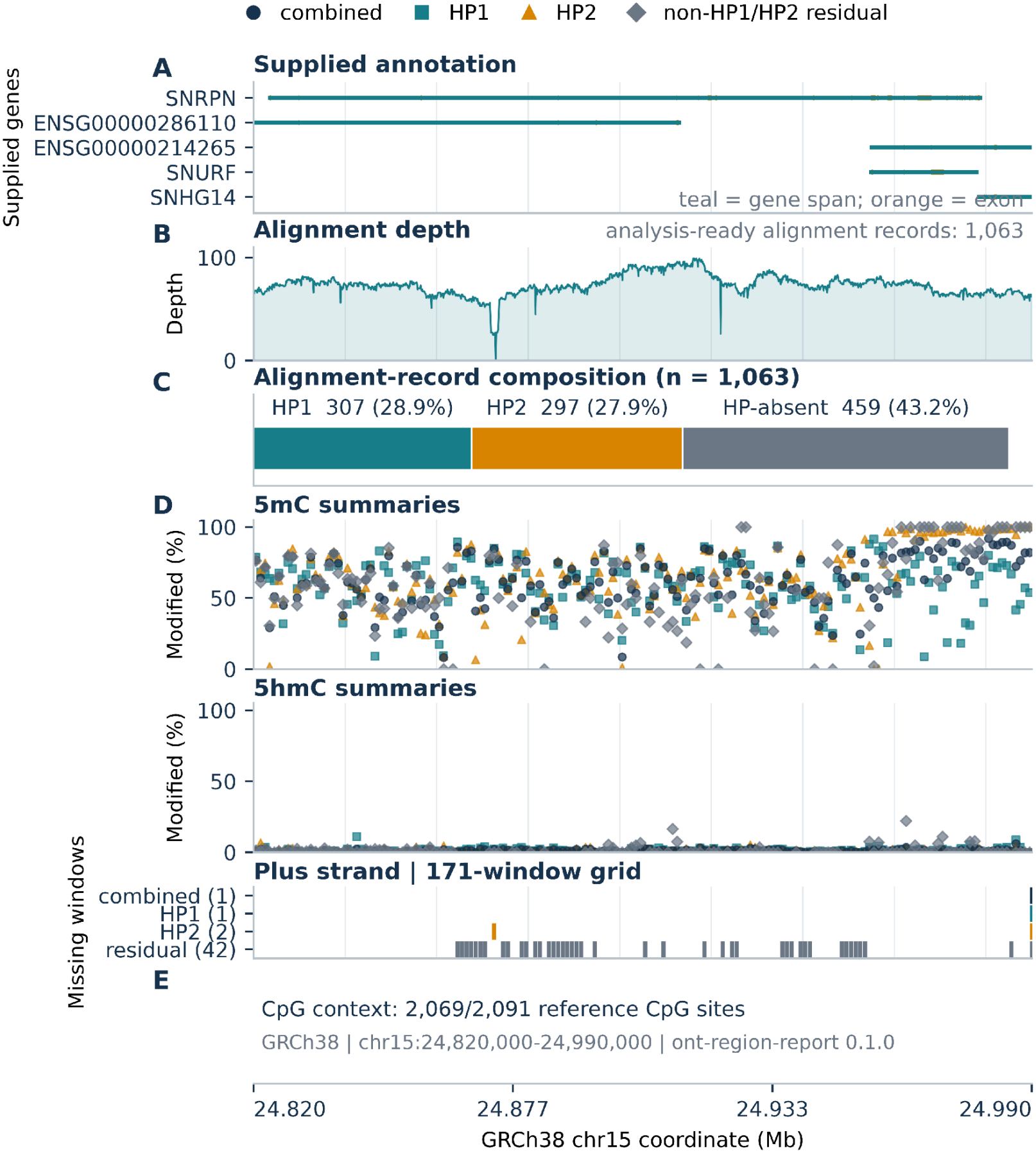
Integrated regional report for the HG002 SNRPN interval. (A) Selected gene spans and exon positions from the supplied annotation. (B) Alignment depth after the analysis-readiness filters, sampled across the interval for display. (C) The 1,063 retained alignment records grouped as HP1, HP2, or lacking an HP tag. (D) Summaries of m (5mC) and h (5hmC) calls across plus-strand windows for the combined, HP1, HP2, and user-declared non-HP1/HP2 residual tracks. Percent modified was calculated within each observed window and track as 100 times the summed modified-call count divided by summed valid coverage. Vertical marks indicate plus-strand windows without a modification estimate (171 windows per track): combined, 1; HP1, 1; HP2, 2; and residual, 42. Missing positions were identical for m and h and are displayed once per track. (E) CpG representation and report identity; 2,069 of 2,091 reference CpG sites were represented in at least one supplied track. The panels summarize reporting from one individual at one locus. Figure 2 is a manuscript-prepared visualization of report outputs.

Alignment coverage extended across nearly the entire 170,001-bp interval, with nonzero depth at 169,975 bases and a mean depth of 73.11× after filtering (Figure 2B; Supplementary Table S4). Modification observations represented 2,069 of the 2,091 reference CpG sites in at least one supplied dataset (Figure 2E). At a minimum of one valid call per site, the combined, HP1 and HP2 groups lacked estimates in 1, 1 and 2 of the 171 windows, respectively, for both modifications on each strand. The residual group lacked estimates in 42 plus-strand windows and 47 minus-strand windows (Figure 2D; Supplementary Table S4).

### 4.2 Sensitivity of regional estimates to filtering

Increasing the minimum coverage from 1 to 10 valid calls per site left the combined minus-strand 5mC estimate nearly unchanged (64.375% to 64.371%) but raised the residual estimate from 62.759% to 64.723% (Supplementary Table S4). This contrasting response was accompanied by different retention of contributing sites: 2,050 of 2,068 sites remained in the combined profile, compared with 402 of 1,233 in the residual profile. The corresponding valid-call totals decreased from 62,268 to 62,138 in the combined track and from 8,386 to 6,432 in the residual track.

Increasing the minimum alignment mapping quality from 0 to 30 reduced the number of retained alignment records from 1,063 to 1,058; mean interval depth changed from 73.1122× to 73.1048× (Supplementary Table S4). Window completeness was evaluated only at the baseline threshold of one valid call per site (Figure 2D; Supplementary Table S4).

### 4.3 Regional modification profiles at POLG in five fibroblast samples

In four of the five fibroblast samples from patients with mitochondrial disease, regional POLG 5mC estimates were higher in the ungrouped data than in both haplotype datasets (R2026-132, R2026-133, R2026-134 and R2026-136). R2026-134 had the highest ungrouped estimate, 87.7%, compared with 58.5% for HP1 and 67.0% for HP2. R2026-135 showed the opposite ordering, with an ungrouped estimate of 60.2% compared with 69.3% and 72.8% for HP1 and HP2, respectively (Figure 3; Supplementary Table S5).

**Figure 3.**
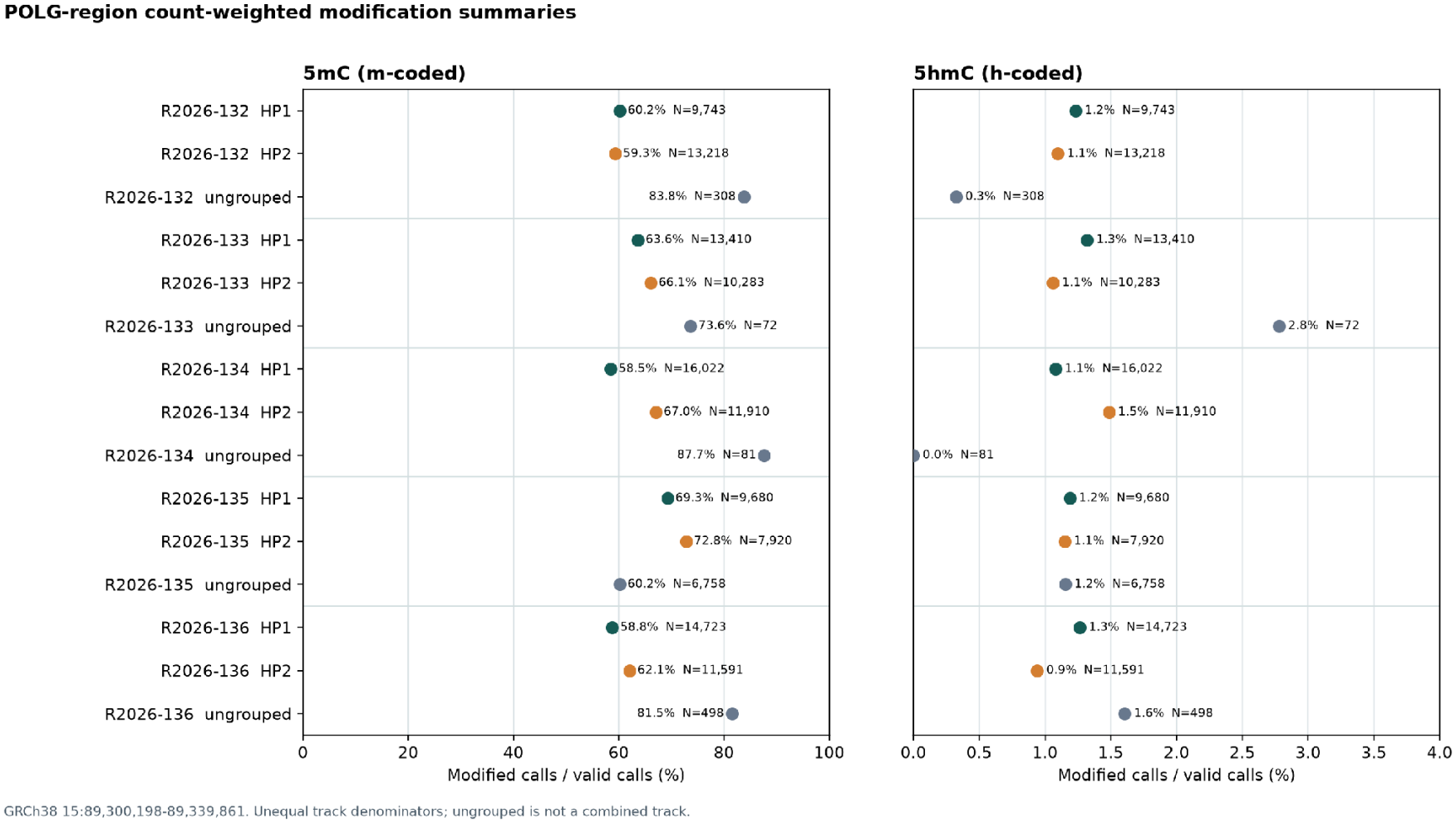
Count-weighted modified-call fractions in five fibroblast samples at the *POLG* interval, GRCh38 chr15:89,300,198–89,339,861 (39,664 bp, one-based inclusive). Each row shows one sample and one supplied track: HP1, HP2, or EPI2ME-ungrouped; HP1 and HP2 are within-sample track labels. Teal, orange, and slate points denote these tracks, respectively. The left panel shows m-coded 5mC on a 0–100% axis; the right shows h-coded 5hmC on a 0–4% axis. Percentages are 100 × summed modified calls divided by summed valid calls within each sample and track; N labels give valid-call denominators. The source summaries retain the recorded strand category (.). This comparison was prepared from the individual sample reports. No combined bedMethyl track was supplied; EPI2ME-ungrouped retains its supplied label and is not designated as a verified HP-tag-absent residual. The 0.0% h-coded value corresponds to 0 of 81 valid calls.

**Figure 4.**
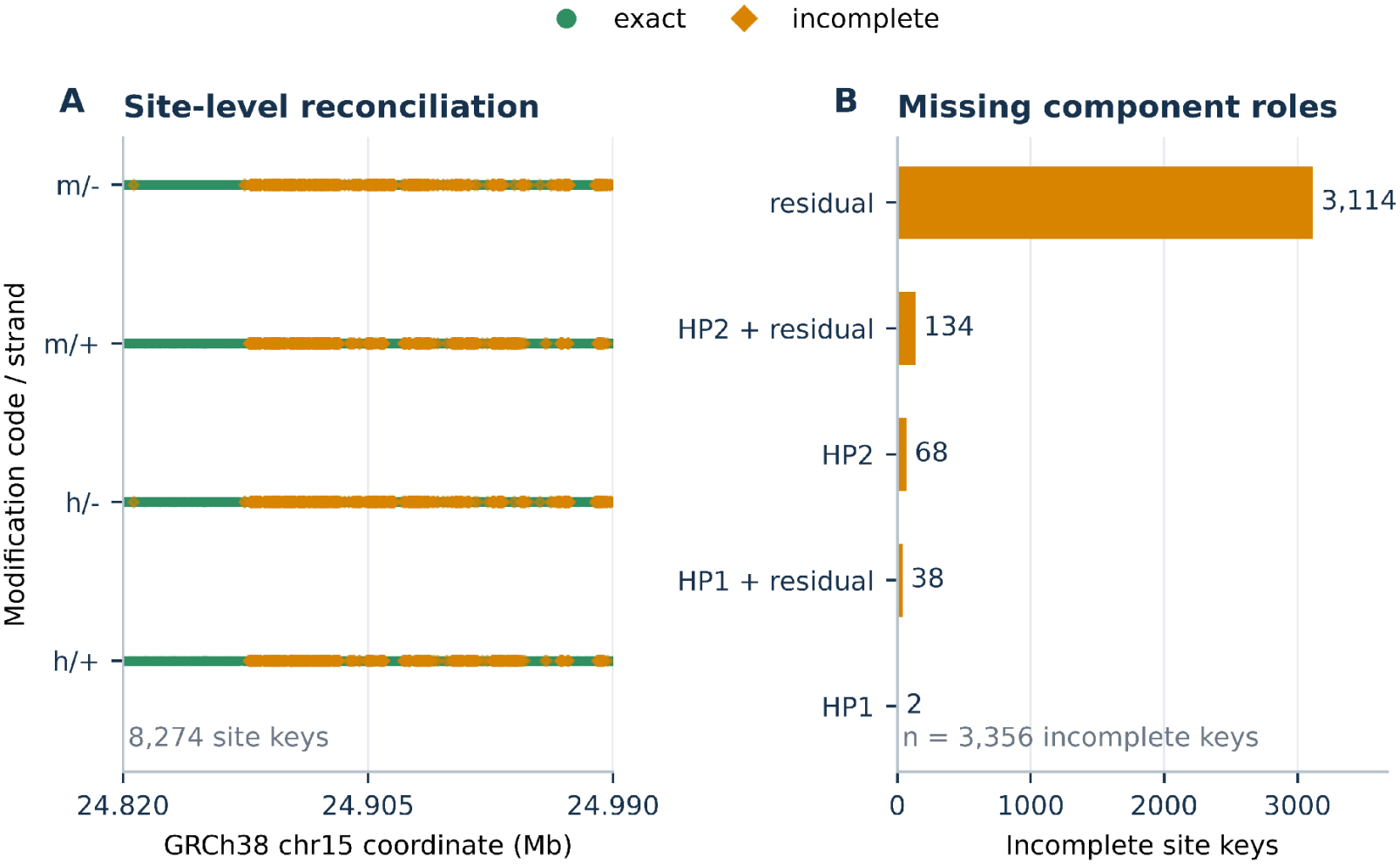
Site reconciliation across the HG002 SNRPN interval. (A) Genomic distribution of reconciliation status across 8,274 combined-track site keys, stratified by modification code and strand. Here, m denotes 5mC, h denotes 5hmC, and + and − indicate the reported strand. Among the evaluated keys, 4,918 were exact, with all three declared component rows present and equality between the combined row and their sums across eight prespecified count fields; 3,356 had incomplete component evidence. (B) Component roles absent among the incomplete keys: non-HP1/HP2 residual, 3,114; HP2 and residual, 134; HP2, 68; HP1 and residual, 38; and HP1, 2. The statuses summarize record presence and count consistency among the declared bedMethyl tracks. Displayed genomic positions are numbered from one.

R2026-135 also had 6,758 valid calls in the ungrouped data, compared with 72–498 in the other four samples. In the alignment data, 25.5% of its retained records carried HP=1 or HP=2, compared with 81.5–87.5% in the other samples (Supplementary Table S5). The highest ungrouped 5mC estimate, in R2026-134, was supported by 71 modified calls among 81 valid calls.

Regional 5hmC estimates were lower than 5mC estimates across the five reports, ranging from 0.9% to 1.5% in the haplotype datasets and from 0.0% to 2.8% in the ungrouped data. R2026-133 had the highest ungrouped 5hmC estimate, 2.8%, based on two modified calls among 72 valid calls. In R2026-135, the ungrouped estimate was 1.2%, supported by 78 modified calls among 6,758 valid calls (Figure 3; Supplementary Table S5).

### 4.4 Concordance of modification counts and regional estimates

The combined modification counts at *SNRPN* agreed with the sum of the HP1, HP2 and residual counts wherever all three components were represented. This agreement held across all eight count fields in 4,918 of 8,274 comparisons, each defined by genomic position, strand and modification (Figures 1D and 4; Supplementary Table S2). Missing component observations limited assessment in the remaining 3,356 comparisons; 3,114 lacked only the residual record. Omission of the HP1 record at a prespecified site produced an incomplete comparison, whereas alteration of its counts produced a mismatch (Supplementary Table S4).

Analysis of the same input data using an independent implementation reproduced the 5mC and 5hmC profiles across every observed 1-kb window, including the modified and valid call totals underlying each estimate. Agreement also extended to the overlaps with annotated genes, transcripts and exons (Supplementary Methods).

### 4.5 Reproducibility and computational requirements

Regional coverage and DNA modification estimates from native *H. pylori* 26695 data were reproducible across repeated analyses and equivalent input representations at each of four interval sizes from 1 kb to 1 Mb. Alignment summaries were identical between BAM and CRAM inputs, and modification summaries were identical between plain and compressed bedMethyl inputs. The same tabulated results were obtained in all three repetitions of each configuration, covering 48 analyses (Figure 5A; Supplementary Table S3).

**Figure 5.**
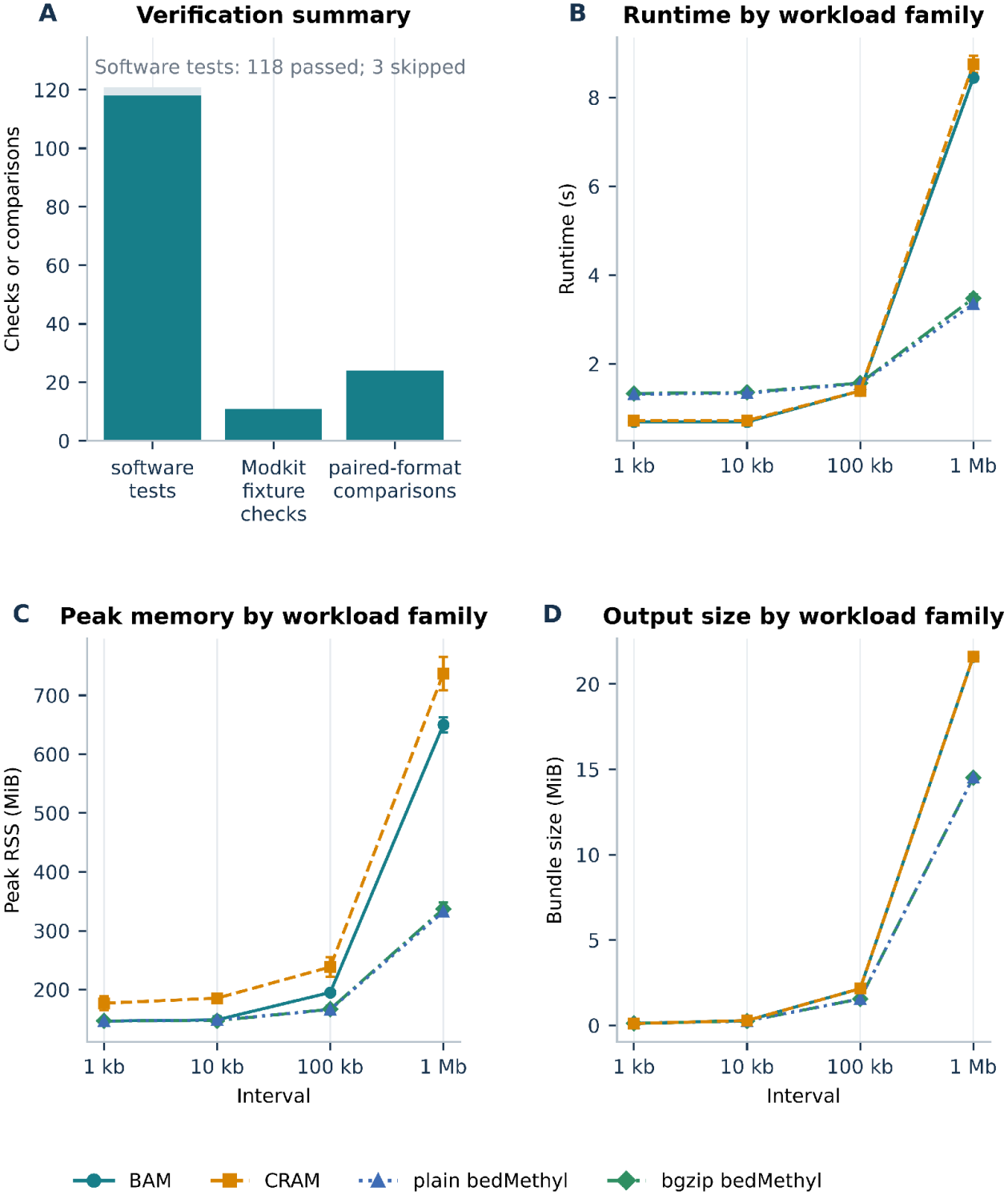
Software verification and descriptive resource measurements. (A) The software test suite included 121 collected tests, of which 118 passed and 3 were skipped; all 11 prespecified Modkit fixture checks passed; and all 24 paired-format comparisons were exact. The gray segment denotes the three skipped tests. (B) Mean runtime, (C) mean peak resident memory and (D) mean output bundle size for alignment-only (BAM or CRAM) and bedMethyl-only (plain or bgzip) workloads across intervals from 1 kb to 1 Mb. All workloads included the reference sequence. Means were calculated from three sequential repetitions for each input representation and interval size. Error bars in panels B and C show the sample standard deviation; output size was identical across repetitions within each condition. These measurements describe sequential runs on one computer using one dataset and characterize resource use within the tested workloads.

The computational cost of extending the genomic interval differed between the two analyses. As interval size increased from 1 kb to 1 Mb, mean runtime rose from 0.69–0.72 to 8.44–8.75 s for alignment analysis and from 1.32–1.34 to 3.35–3.48 s for analysis of modification count data (Figure 5B). At 1 Mb, mean peak memory ranged from 332.4 to 737.2 MiB across these separate analyses on one computer. The corresponding report sizes and measurements for each input representation are provided in Figure 5C–D and Supplementary Table S3.

## 5. Discussion and Limitations

The *SNRPN* and *POLG* applications illustrate how regional methylation profiles can be interpreted through their spatial distribution and the observations contributing to each estimate. At *SNRPN*, similar interval averages for HP1 and HP2 coexisted with local differences in 5mC, indicating that an aggregate estimate can obscure variation within the locus (Figure 2). Across the five *POLG* samples, differences in modification levels were accompanied by unequal call support.

Increasing the minimum number of valid calls per site retained nearly all sites in the combined *SNRPN* profile but excluded most sites from the residual profile. The residual minus-strand 5mC estimate changed while most valid calls were retained, illustrating the distinct information provided by contributing sites and valid-call totals (Supplementary Table S4). Similarly, extensive alignment coverage coexisted with missing modification estimates in some residual windows at the baseline threshold. Preserving these gaps distinguishes a region without retained modification observations from one with observed zero modification.

The five *POLG* reports demonstrate descriptive characterization across fibroblast samples from patients with mitochondrial disease (Figure 3). The relationship between haplotype and ungrouped 5mC estimates varied among samples, while the number of valid calls in the ungrouped data also varied substantially. For ungrouped 5hmC, the highest percentage and the largest number of modified calls occurred in different samples, illustrating why low modification estimates require their underlying counts. Haplotype assignment provides a separate description of the alignment data; HP1 and HP2 denote haplotypes within each sample, with parental correspondence across samples requiring separate verification (Supplementary Table S5).

Regional methylation estimates are weighted by valid calls, so their interpretation depends on how the contributing observations represent the locus. The *SNRPN* filtering response and the unequal call support across *POLG* samples illustrate two aspects of this dependence: the sites included in an estimate and the number of observations underlying it. Interpreting regional differences therefore requires considering methylation level together with the genomic distribution and abundance of the observations used to calculate it.

ont-region-report enables examination of whether similar interval averages reflect similar local methylation patterns. Relating these patterns to genomic and haplotype context and to the calls supporting them provides a quantitative basis for characterizing epigenetic variation within a genomic region of interest.

## 6. Conclusion

ont-region-report provides regional DNA modification profiles that retain the observations underlying their estimation. This supports locus-focused epigenetic characterization from existing ONT data, with local variation and differences among regional estimates interpreted in relation to their quantitative support.

## Software Availability

The source repository is available under the BSD 3-Clause license at <https://github.com/elissonnog/ont-region-report>. Continuous-integration and public-data workflows are configured through GitHub Actions. The registered software-regression record identifies the tested source revision. Regional report manifests identify package version 0.1.0 without recording a Git revision. The source revision used for the historical *POLG* reports was identified from archived source, installed files, and execution records. The Supplementary Methods identify the tested source revision and describe how it was verified. A tagged release and archival DOI remain to be prepared for citation.

## Data Availability

The Modkit v0.6.4 regression files are available under the ONT Public License v1.0 [6]. The HG002 haplotagged alignment for GRCh38 chr15:24,820,000–24,990,000 is available in Oxford Nanopore’s GIAB 2023.05 release (BioSample SAMN03283347) [10,11]. The four regional modification tracks are separate analysis inputs (Supplementary Methods). GENCODE release 50 is available from EMBL-EBI [12]. The native and whole-genome-amplified *H. pylori* modBAMs were obtained from release V0.2 of the ONT Methylation Benchmarking Datasets through the AWS Registry of Open Data under the MIT License [13,14]. Related 5-kHz native and amplified libraries are archived under BioProject PRJNA1172918 (SRR30993110 and SRR30993115, respectively).

The five historical *POLG* reports derive from de-identified internal patient-derived fibroblast data, with author-attested permission for publication of de-identified results and restricted access to underlying data. Figure 3 shows 5mC and 5hmC estimates; Supplementary Table S5 provides 5mC counts and HP-tag fractions. The responsible custodian and institutional access procedure remain to be specified before submission. The analysis log documents the commands or scripts, computing environment and input and output manifests for each evaluation. Individual report manifests record input fingerprints, build parameters, software versions and, where available, output paths, sizes and checksums.

## Author Contributions

E. Nogueira L.: Conceptualization, Software, Methodology, Validation, Formal analysis, Visualization, Data curation, Writing. X. Gai: Writing and Reviewing.

## Acknowledgements

[Acknowledgements to be supplied.]

