## Supplemental File for "ont-region-report: an auditable gene centered regional evidence report for Oxford Nanopore sequencing"

### Supplementary Material

#### Supplementary Methods

##### Input configuration and execution

For each report, a YAML configuration specifies the sample identifier, genomic interval, indexed reference FASTA, output directory, and at least one indexed BAM/CRAM alignment file or complete 18-column bedMethyl file. The interval is entered as one-based inclusive and converted internally to zero-based, half-open coordinates. Optional inputs include an indexed VCF/BCF and GTF/GFF3 annotation; an assembly identifier is required when annotation is supplied. The commands below validate and build reports from the example configurations.

bedMethyl input files are scanned linearly. Records with numeric or unsupported modification codes remain in the methylation tables but are not assigned to CpG context. Optional regional exports can contain sample identifiers, read tags, nucleotide sequence or genotype and require appropriate controls before sharing.

##### Software verification design

All manuscript analyses used ont-region-report version 0.1.0. Verification was divided into a network-independent regression family and separately enabled public-data checks. The registered P1 summary records 121 collected tests, 118 passes, and three skips, but does not identify the skipped tests or their reasons. Against pinned Modkit v0.6.4 resources, the prespecified set comprised nine independent fixture comparisons and two repeat-build determinism checks, for eleven checks in total. The independent comparisons covered alignment classes, HP, PS, and MAPQ summaries, base-level depth, complete bedMethyl count identities, and reference and observed CpG context. The public-data workflow comprised three separately enabled tests. Additional recorded checks included Ruff and mypy, source and wheel builds, installed-wheel import, and command-line smoke tests. The repository configures hosted continuous integration for Linux with Python versions 3.10 through 3.13 and macOS with Python 3.13; these statements describe workflow configuration, not a registered hosted-run result.

All 11 checks using Modkit version 0.6.4 resources and all three separately enabled public-data tests passed.

Software regression tests covered coordinate and interval handling, bedMethyl parsing and count identities, modification codes and strands, missing sites and duplicate conflicts, haplotype and phase-set (PS) tag values, alignment filters, annotation overlap, output safety, and deterministic failure behavior. Ten resources distributed with Modkit version 0.6.4 were selected as pinned alignment, bedMethyl, and reference examples [6]. Independent comparisons recalculated alignment classes, summaries of HP and PS tags and mapping quality (MAPQ) and per-base depth with samtools [3]; separate standard-library calculations checked bedMethyl identities, count-weighted estimates and strand-aware CpG sites.

The Modkit v0.6.4 regression example can be reproduced from a clean checkout with:

```
python3 -m venv .venv
source .venv/bin/activate
python -m pip install .
ont-region-report demo fetch --output .cache/modkit-v0.6.4
export ONT_REGION_REPORT_PUBLIC_DATA="$PWD/.cache/modkit-v0.6.4"
ont-region-report validate examples/public-alignment.yaml
ont-region-report build examples/public-alignment.yaml --overwrite
ont-region-report validate examples/public-methylation.yaml
ont-region-report build examples/public-methylation.yaml --overwrite
```

The literal configuration and output labels are: `combined_all_reads` for the combined track; `haplotype_1` and `haplotype_2` for HP1 and HP2; and `unphased_only` for the user-declared residual role. The output labels `HP tag absent` and `other:<value>` distinguish records without HP from other observed tag values. The accepted sort-order values are `coordinate` and `unknown`; `queryname` and `unsorted` are rejected. The optional requested-contig reference checksum uses the SAM field `M5`; explicit missing table values are represented by `NA`. The recognized leading modification codes for CpG-context mapping are `m`, `h`, `f`, and `c`. These mappings complement the exact validate/build commands above and the site-key/status definitions in Algorithm S2.

#### HG002 regional inputs and declared track roles

For HG002 (NA24385; BioSample SAMN03283347), the regional alignment hg002.snrpn.bam covered GRCh38 chr15:24,820,000–24,990,000. Its 1,172 alignment records matched the corresponding interval of the public haplotagged BAM from the GIAB 2023.05 release [10,11], including record order and tags. The comparison used SAM records without file headers. The chr15 reference sequence was selected by the BAM-header M5 digest f036bd11158407596ca6bf3581454706; an independently retrieved sequence with a different digest was rejected. GENCODE v50 basic annotation was subset to the interval after verification of the source archive checksum.

Four separate regional bedMethyl inputs were analyzed alongside the alignment: snrpn_combined.bedmethyl, snrpn_hp1.bedmethyl, snrpn_hp2.bedmethyl and snrpn.hp_absent.bedmethyl. Their declared roles were combined, HP1, HP2 and non-HP1/HP2 residual, respectively. The public alignment comparison did not establish the origin of these modification files. Records were evaluated separately by modification code and strand. The package reconciled eight Modkit count fields at each contig/start/end/strand/modification-code key.

#### Independent recalculation for HG002

The independent recalculation used the standard library and did not import package code, tests, or validation utilities. It compared site-key and role-presence reconciliation, the eight count fields and resulting statuses, 2,542 observed 1-kb window-summary rows, and gene, transcript, and exon feature-overlap rows. The recalculation output is included in the accompanying reproducibility materials.

The independent recalculation agreed with the package outputs across all eight site-level count fields, all 2,542 observed one-kilobase window summaries and all 1,328 gene, transcript and exon overlap records. It reproduced the presence or absence of component records in each comparison without using package code.

#### Technical controls and scaling

The technical controls were native and whole-genome-amplified *Helicobacter pylori* strain 26695 modBAMs from release V0.2 of the ONT Methylation Benchmarking Datasets [13,14]: HP26695_WT_5kHz_sup_v5.2r1_5mCG.bam and HP26695_WGA_5kHz_sup_v5.2r1_5mCG.bam. Related libraries are archived under PRJNA1172918 (native: SRR30993110; amplified: SRR30993115). The analyses used the release files. Modkit pileup used CpG 5mC and a probability threshold of 0.8. We evaluated report construction using overlapping alignment-record counts and validated bedMethyl-row counts; caller sensitivity, specificity and calibration were not assessed.

Reports were generated from both native and whole-genome-amplified *H. pylori* 26695 inputs, each with alignment and reference data and a combined track as the only bedMethyl input. The native input contributed 41,833 overlapping alignment records and 117,097 validated bedMethyl rows; the whole-genome-amplified input contributed 100,628 alignment records and 117,098 validated bedMethyl rows. These evaluations assessed report construction rather than methylation-calling accuracy.

Scaling used the native input at 1 kb, 10 kb, 100 kb, and 1 Mb. BAM, CRAM, plain bedMethyl, and bgzip bedMethyl modes were each run three times. Wall clock time, peak resident memory and output size were recorded. Scientific table hashes, rather than figure bytes, were compared across matched formats and repetitions. Runs were performed sequentially in a fixed order on one computer; no preliminary run or cache control procedure was used. The prospective scaling evaluation used the registered package candidate described above, and its execution provenance is provided in the accompanying reproducibility materials.

The BAM and CRAM configurations contained the corresponding alignment and reference FASTA, with no bedMethyl input. The plain and bgzip bedMethyl configurations contained the reference FASTA and one combined modification track, with no alignment input. No configuration supplied gene annotation. All used 1-kb windows and a minimum of one valid call per site, with SVG output, regional assets and IGV reports disabled. Alignment configurations used MAPQ 0 and excluded unmapped, secondary, supplementary, QC-failed and duplicate records. Format equivalence was evaluated within the BAM–CRAM and plain–bgzip pairs; alignment-only and bedMethyl-only builds represent different reporting workloads.

#### Sensitivity and perturbation analysis

Alignment summaries were repeated at minimum MAPQ 0, 20, and 30. Regional bedMethyl summaries, including site-row counts and valid-call denominators, were recalculated at minimum valid coverage 1, 5, and 10. Separately, sparse-window output rows at baseline minimum coverage 1 were compared with the interval-anchored 171-window grid to summarize emitted-window completeness. This window-grid comparison describes the baseline output; the coverage-threshold sensitivity table describes regional summaries at each threshold. Two reconciliation controls removed one HP1 row or altered prespecified HP1 count fields for a target key; the observed output status was recorded for each perturbation.

#### Historical POLG report application

Five existing reports used the GRCh38 interval chr15:89,300,198–89,339,861 (39,664 bp, one-based inclusive), the supplied chromosome 15 reference, and annotation labelled Ensembl 109. Each retained configuration specified 500-bp windows, minimum valid coverage 1, MAPQ 0, and exclusion of unmapped, secondary, supplementary, QC-failed, and duplicate alignments. Inputs were separate alignments and HP1, HP2, and EPI2ME-ungrouped bedMethyl tracks; no combined track was supplied. The native reports contain per-sample alignment and methylation-track summaries. Historical verification compared total and analysis-ready alignment counts with samtools and matched 30 of 30 sample/track/modification-code summary rows against bounded source bedMethyl rows. It did not independently rederive HP-tag numerators. The five reports are a historical descriptive application, not part of the prospective validation set.

For these historical reports, the native manifests record package version 0.1.0 and a null `source_revision`. The registered P1 software-regression record identifies source commit `b78bd6752a658a5d488a6b29bc79cdb4614a6ab5`. Separately, all 21 installed Python files from the POLG environment matched archived source, and archived `src/` files plus `pyproject.toml` matched 25 Git blobs at that same commit; execution receipts record the completed POLG jobs. Thus P1 is bound by its regression record, while the POLG reports are bound by archived-source, installed-file, and execution evidence. The POLG manifest field remains null and is not the source of that binding.

#### Supplementary Algorithm S1. Validated staged bundle construction

```
Input: configuration C, output path O
Output: published BundleResult

1  Validate reference, indexes, coordinates, alignment, roles,
       complete bedMethyl records, optional variants, and annotation; store the result in V
2  If V contains an error, stop with nonzero status and no report
3  Reject unsafe output roots and symlink outputs
4  Acquire a directory lock, reject unrecognized overwrite targets,
       and create sibling stage S
5  Summarize analysis-ready alignment, HP/PS, MAPQ, length, and depth
6  Parse and stratify bedMethyl; calculate count-weighted per-track
       and observed-window summaries
7  Evaluate declared role reconciliation when eligible and summarize
       reference and observed CpG sites
8  Annotate the interval and observed methylation sites when annotation is supplied
9  Write TSV, validation JSON, figures, HTML, optional regional assets, and manifest to S
10 Fingerprint declared input files and generated staged artifacts with
       SHA-256; record artifact paths relative to S
11 If O is absent, rename S to O
12 Otherwise, rename recognized O to backup B and rename S to O
13 If publication rename fails, restore B and stop
14 Attempt to remove B; retain the published output and warn if cleanup fails
15 Release the lock and return the published paths

The procedure provides sibling-stage publication and restoration of a recognized
prior bundle when a caught publication exception occurs. It does not provide crash
durability or transactional filesystem semantics.
```

#### Supplementary Algorithm S2. Site-wise reconciliation of declared combined and component tracks

The reconciliation unit is a record identified by contig, start, end, strand and modification code. The eight compared fields are valid coverage (bedMethyl column 10), modified calls (12), canonical calls (13), other-modified calls (14), deletions (15), failed calls (16), different-base calls (17) and no-calls (18), using one-based column numbering [6]. Column 11 contains the modification percentage and is not an additional count field; column 5 repeats valid coverage as the score.

Valid coverage is the sum of modified, canonical and other-modified calls. Modified calls support the modification specified by the record; canonical calls support the corresponding unmodified base, and other-modified calls support another modification of that base. Deletion counts represent reads with a deletion at the position; failed calls fall below the modification-call probability threshold; different-base counts represent a different canonical base; and no-calls represent the expected canonical base without a modification call. These last four categories are excluded from valid coverage [6]. The regional percentage therefore uses valid calls, not total alignment depth.

```
Input: declared combined C, HP1 H1, HP2 H2, and non-HP1/HP2 residual R tracks
Output: site table Q and reconciliation summary U

1  Require track role, track label, percent_modified, the five site-key
       fields, and eight count fields
2  Proceed only when C contains records and H1, H2, and R are all declared;
       otherwise return empty reconciliation tables
3  Index each role by contig, start, end, strand, and modification code
4  Define K as the union of keys across C, H1, H2, and R
5  For each sorted key k in K:
6      identify combined row c, observed component rows P, and missing components M
7      if P is nonempty, define T as the field-wise sums over the observed components
       for all eight counts; otherwise T remains missing
8      if c is absent, assign components_only
```

```
9      else if P is empty, assign combined_only
10     else if M is nonempty, assign incomplete_components
11     else assign exact if c equals T in every count field,
                   otherwise assign count_mismatch
12     for each count field, retain the combined count when c is present,
       T when P is nonempty, and delta c - T only when both are present;
       otherwise retain the corresponding value as missing
13     append role presence, missing roles, counts, deltas, and status to Q
14 Summarize statuses in U; when exact or count_mismatch keys exist,
       calculate exact_fraction_among_comparable as exact / (exact + count_mismatch)
15 Return Q and U
```

#### Supplementary Table S1. Analysis inputs and reference resources

| Input | Source or version | Exact material used | Evaluation role |
| --- | --- | --- | --- |
| HG002 regional alignment | ONT GIAB 2023.05 [10,11] | hg002.snrpn.bam; GRCh38 chr15:24,820,000-24,990,000 | regional demonstration |
| Regional modification tracks | Separate analysis inputs | Combined, HP1, HP2 and residual bedMethyl files (see Supplementary Methods) | Regional modification estimates and site-level count comparisons |
| Chromosome 15 reference | GRCh38 | chr15.grch38-no-alt.fa; M5 f036bd11158407596ca6bf3581454706 | reference and CpG context |
| GENCODE basic annotation | release 50, GRCh38.p14 [12] | interval GTF | annotation input |
| Internal POLG report application | author-attested de-identified patient-derived fibroblast data | five reports, R2026-132 through R2026-136; GRCh38 chr15:89,300,198–89,339,861 | historical descriptive application; restricted source data |
| *H. pylori* native modBAM | dataset V0.2 [13,14] | HP26695_WT_5kHz_sup_v5.2r1_5mCG.bam | technical control and scaling |
| *H. pylori* WGA modBAM | dataset V0.2 [13,14] | HP26695_WGA_5kHz_sup_v5.2r1_5mCG.bam | technical control |
| *H. pylori* reference | NC_018939.1 | matched reference FASTA | reference and CpG context |

Table S1 identifies the regional BAM by release and interval. File sizes and SHA-256 checksums identify the analyzed files in the machine-readable provenance materials.

#### Supplementary Table S2. Four-role reconciliation

| Status | HG002 site keys | Interpretation |
| --- | --- | --- |
| Exact | 4,918 | Combined and all three component tracks were observed; all eight count fields agreed. |
| Incomplete components | 3,356 | A combined row was observed, but at least one declared component had no row at that key. |
| Count mismatch | 0 | All three component rows were observed, but their counts did not equal the combined row. |
| Combined only | 0 | The combined row had no component evidence. |
| Components only | 0 | Component evidence had no combined row. |

The exact fraction among fully comparable keys was 1.0. For incomplete keys, observed component rows retained numeric partial totals and deltas; absent component evidence was not converted to zero.

#### Supplementary Table S3. Scaling summary

| Mode | Interval | Mean runtime (s) | Mean peak RSS (MiB) | Mean output (MiB) |
| --- | --- | --- | --- | --- |
| BAM | 1 kb | 0.695 | 146.4 | 0.106 |
| BAM | 1 Mb | 8.440 | 650.0 | 21.596 |
| CRAM | 1 kb | 0.723 | 176.7 | 0.106 |

| Mode | Interval | Mean runtime (s) | Mean peak RSS (MiB) | Mean output (MiB) |
| --- | --- | --- | --- | --- |
| CRAM | 1 Mb | 8.749 | 737.2 | 21.596 |
| bedMethyl | 1 kb | 1.317 | 146.5 | 0.119 |
| bedMethyl | 1 Mb | 3.349 | 332.4 | 14.520 |
| bedMethyl bgzip | 1 kb | 1.336 | 146.7 | 0.119 |
| bedMethyl bgzip | 1 Mb | 3.479 | 337.1 | 14.520 |

Values are descriptive means from three runs on one computer. Scientific tables matched exactly in all 12 BAM/CRAM comparisons and all 12 plain/bgzip bedMethyl comparisons. Across the 16 combinations of input representation and interval size, table hashes were identical across the three repetitions, yielding 32 comparisons of the second and third runs with the first.

#### Supplementary Table S4. Sensitivity and reconciliation controls

| Analysis | Setting or perturbation | Result |
| --- | --- | --- |
| Alignment filter | MAPQ 0 | 1,063 analysis-ready alignments; mean depth 73.1122; 169,975 bases with nonzero coverage; 604 records with HP=1 or HP=2; HP tag fraction 0.5682 |
| Alignment filter | MAPQ 20 | 1,062 analysis-ready alignments; mean depth 73.1109; 604 records with HP=1 or HP=2; HP tag fraction 0.5687 |
| Alignment filter | MAPQ 30 | 1,058 analysis-ready alignments; mean depth 73.1048; 602 records with HP=1 or HP=2; HP tag fraction 0.5690 |
| Baseline emitted-window completeness | minimum valid coverage 1; compare observed output rows with the 171-window interval grid, by role, code, and strand | Absent windows out of 171 per modification code (combined/HP1/HP2/residual): plus strand, 1/1/2/42; minus strand, 1/1/2/47. |
| Reconciliation | baseline | 4,918 exact; 0 mismatch; 3,356 incomplete |
| Reconciliation | one HP1 row removed | target incomplete; 4,917 exact; 3,357 incomplete |
| Reconciliation | prespecified HP1 count fields altered | target mismatch; 4,917 exact; 1 mismatch; 3,356 incomplete |

Coverage-threshold sensitivity for regional summaries is shown below for every observed role, modification code, and strand. Section 4.2 discusses the combined and residual minus-strand 5mC estimate and retention contrast; the table retains the full estimates and denominators. Rows is the retained site-row count and valid is the summed valid-call denominator. The final column is the endpoint percentage-point change in the count-weighted regional estimate from minimum valid coverage 1 to 10. Threshold 5 was evaluated and is retained in the registered sensitivity table but is not displayed in this endpoint summary. The separate emitted-window completeness counts in the table above are from the baseline minimum-coverage-1 output only.

| Track | Code | Strand | Rows at 1 | Valid at 1 | Weighted % at 1 | Rows at 10 | Valid at 10 | Weighted % at 10 | Change |
| --- | --- | --- | --- | --- | --- | --- | --- | --- | --- |
| HP1 | h | + | 2,059 | 27,298 | 1.480 | 1,540 | 23,797 | 1.349 | -0.131 |
| HP1 | h | - | 2,058 | 24,934 | 1.396 | 1,485 | 21,637 | 1.216 | -0.180 |
| HP1 | m | + | 2,059 | 27,298 | 65.591 | 1,540 | 23,797 | 65.987 | +0.396 |
| HP1 | m | - | 2,058 | 24,934 | 64.161 | 1,485 | 21,637 | 64.436 | +0.275 |
| HP2 | h | + | 2,018 | 32,334 | 1.185 | 1,759 | 30,418 | 1.124 | -0.060 |
| HP2 | h | - | 2,018 | 28,948 | 1.475 | 1,805 | 27,444 | 1.341 | -0.134 |
| HP2 | m | + | 2,018 | 32,334 | 64.718 | 1,759 | 30,418 | 65.228 | +0.510 |
| HP2 | m | - | 2,018 | 28,948 | 65.027 | 1,805 | 27,444 | 65.187 | +0.160 |
| Combined | h | + | 2,069 | 67,542 | 1.307 | 2,059 | 67,470 | 1.306 | -0.002 |
| Combined | h | - | 2,068 | 62,268 | 1.423 | 2,050 | 62,138 | 1.416 | -0.007 |
| Combined | m | + | 2,069 | 67,542 | 64.745 | 2,059 | 67,470 | 64.755 | +0.010 |
| Combined | m | - | 2,068 | 62,268 | 64.375 | 2,050 | 62,138 | 64.371 | -0.004 |
| Residual | h | + | 1,261 | 7,910 | 1.214 | 390 | 5,830 | 1.081 | -0.133 |
| Residual | h | - | 1,233 | 8,386 | 1.324 | 402 | 6,432 | 1.166 | -0.158 |
| Residual | m | + | 1,261 | 7,910 | 61.934 | 390 | 5,830 | 60.892 | -1.042 |
| Residual | m | - | 1,233 | 8,386 | 62.759 | 402 | 6,432 | 64.723 | +1.964 |

#### Supplementary Table S5. Regional 5mC counts at *POLG* and HP-tag fractions in five fibroblast samples

| Sample | HP=1 or HP=2 / analysis-ready alignments | HP1 m-coded modified / valid calls | HP2 m-coded modified / valid calls | EPI2ME-ungrouped m-coded modified / valid calls |
|---|---|---|---|---|
| R2026-132 | 222/261 (85.1%) | 5,865/9,743 (60.2%) | 7,841/13,218 (59.3%) | 258/308 (83.8%) |
| R2026-133 | 224/256 (87.5%) | 8,529/13,410 (63.6%) | 6,793/10,283 (66.1%) | 53/72 (73.6%) |
| R2026-134 | 216/251 (86.1%) | 9,368/16,022 (58.5%) | 7,982/11,910 (67.0%) | 71/81 (87.7%) |
| R2026-135 | 89/349 (25.5%) | 6,705/9,680 (69.3%) | 5,766/7,920 (72.8%) | 4,066/6,758 (60.2%) |
| R2026-136 | 296/363 (81.5%) | 8,655/14,723 (58.8%) | 7,194/11,591 (62.1%) | 406/498 (81.5%) |

Figure 3 shows the corresponding 5hmC estimates. HP-tag percentages use analysis-ready alignment records as the denominator. The modified-call fractions are the native m-code summaries, shown as modified calls divided by valid calls; valid-call denominators are not read counts. The native strand field for these rows is `.`, reproduced here as the observed category without assigning an upstream pooling interpretation. HP1 and HP2 are report track labels and do not establish equivalent parental haplotypes across samples. EPI2ME-ungrouped is the supplied track label. The five reports contain separate tracks and no combined track; these summaries are descriptive and are not a cross-sample biological comparison. Historical verification matched 30 of 30 sample/track/modification-code summary rows against bounded source bedMethyl rows; HP-tag numerators were not independently rederived.

Ungrouped 5hmC counts were 1 modified call among 308 valid calls in R2026-132 (0.3%), 2 among 72 in R2026-133 (2.8%), 0 among 81 in R2026-134 (0.0%), 78 among 6,758 in R2026-135 (1.2%) and 8 among 498 in R2026-136 (1.6%). These are native h-code regional summaries with the recorded strand category '.', not unique-read counts or independently inferred parental haplotypes.

#### Supplementary Table S6. Site-row assignments to annotation context at the SNRPN interval

| Annotation context | Site rows |
|---|---|
| Promoter | 8,658 |
| Exon | 1,284 |
| Gene-body non-exon | 19,626 |
| Intergenic | 0 |

These are package-assigned site-context categories; the independent oracle reproduced gene, transcript, and exon feature-overlap rows, not these category assignments.

#### Supplementary Table S7. Documented functions of software relevant to regional ONT analysis

| Software | Primary workflow role | Source-documented outputs relevant to regional review |
|---|---|---|
| Methplotlib [15] | Modified-nucleotide visualization | Modified-nucleotide regional plots |
| Methylartist [7] | Modified-base visualization | Modified-base visualizations and visualization modes |
| NanoMethViz [16] | R/Bioconductor long-read methylation visualization | Regional methylation visualizations and visualizations of haplotyped samples |
| Methylmap [8] | Cohort modified-nucleotide visualization | Interactive cohort and regional views |
| Modbamtools [17] | Modified-base BAM manipulation and analysis | Modified-base visualizations, comparisons, heterogeneity, and clustering outputs |

| Software | Primary workflow role | Source-documented outputs relevant to regional review |
| --- | --- | --- |
| NanoMethPhase [18] | Methylation phasing | Phased methylation calls and frequencies; phased read files prepared for genome-browser visualization |
| Megalodon [19] | Legacy upstream raw-signal modified-base and variant calling; official repository marked unsupported and directs current workflows to Dorado, Remora, and Modkit | Browser-compatible modified-base files; phased variant VCF and haplotagged BAM from the documented Megalodon–WhatsHap workflow |
| RBedMethyl [9] | Disk-backed bedMethyl import and regional summaries | Filtered and region-subsetted RBedMethyl objects; region-level summary statistics from bedMethyl input |
| MultiQC [20] | Multi-tool and sample QC aggregation | Multi-tool and sample quality-control summaries |
| regionReport [21] | Region and feature-level reporting | Region and feature-level reports |
| pyGenomeTracks [22] | Genomic track figure generation | Reproducible genomic track figures |
| igv-reports [23] | Interactive HTML reporting for variant review | HTML reports with embedded IGV views for variant inspection |
| ont-region-report | Post-calling regional evidence reporting | Conditional on supplied inputs: alignment and HP/PS summaries, modified-base and CpG-context tables, annotation, four-role declared-track reconciliation, and a provenance manifest |

Entries are limited to functions documented in the reviewed primary papers or versioned documentation and do not imply absence of unlisted capabilities.
